# Arg-Ser-mediated multivalent interactions drive co-phase separation of SRSF1, U2AF1, and U1-70K

**DOI:** 10.64898/2026.12.04.771226

**Authors:** Zihan Zhang, Jamil S. Saad, Jun Zhang

## Abstract

Liquid-liquid phase separation (LLPS) underpins the formation of many membraneless organelles in the cell, including nuclear speckles. Nuclear speckles are tightly coupled with RNA splicing and consist of pre-mRNA and splicing factors rich in Arg-Ser (RS) dipeptide regions. SR proteins, U1-70K, and U2AF1 are of special interest because the interaction of SR proteins with U1-70K and U2AF1 recruit the spliceosome to the 5’ and 3’ splicing sites, respectively. In this study we used these three proteins to examine how interactions among these splicing factors contribute to LLPS. We found that these three proteins undergo co-phase separation in vitro and that U1-70K plays a central role in promoting condensate formation by both SRSF1 and U2AF1. We further identified multiple regions of U2AF1 that contribute to co-LLPS, including its RS region and an electronegative surface on RRM. We demonstrated that the U1-70K BAD1 interacts with the U2AF1 RRM through the electronegative patch. This interaction may contribute to the assembly of U1 and U2 complex. Finally, coarse-grained molecular simulations revealed a network of multivalent interactions involving the phosphorylated SRSF1 RS region, U1-70K BAD1, and the RS and acidic regions of U2AF1. Together, our results demonstrate that interactions among individual spliceosomal factors can directly promote co-LLPS and reveal a molecular interaction network through which splicing factors may be organized within nuclear speckles.

## INTRODUCTION

Liquid-liquid phase separation (LLPS) is a physicochemical process in which multivalent interactions among biomolecules drive their enrichment into a condensed phase that remains dynamically exchangeable with the surrounding solution^1-6^. These interactions can include electrostatic interactions, hydrogen bonding, cation–π interactions, and π–π interactions^7-9^.

Because the interactions that maintain condensates are typically multivalent but individually weak, LLPS provides a mechanism for concentrating selected biomolecules while preserving their dynamic mobility. This property makes LLPS particularly well suited for organizing biochemical reactions in cells without the need for membrane-bound compartments^2,6^. Indeed, LLPS has been implicated in the formation and organization of numerous membraneless cellular compartments, where the local concentration and composition of biomolecules can facilitate otherwise inefficient or transient molecular interactions^2,10^.

Nuclear speckles are prominent nuclear condensates enriched in pre-mRNA splicing and RNA-processing factors. They reside primarily within interchromatin regions and contain hundreds of proteins and RNA species involved in RNA metabolism^11-13^. A large fraction of nuclear speckle proteins contain Arg/Ser-rich (RS) regions, including the canonical Ser/Arg-rich splicing factors (SR proteins) and a larger group of SR-like proteins^14-16^. Human SR proteins comprise 12 members and are generally characterized by one or two N-terminal RNA-recognition motifs (RRMs) and a C-terminal RS region^17,18^. In addition, over 100 SR-like proteins contain RS-rich sequences of varying length and composition. These include several core components of the spliceosome and nuclear speckle, such as U1-70K, U2AF1 (previously known as U2AF35), SON, SRRM2, and the CDC-like kinases (CLKs)^14^. The abundance of RS-rich proteins in nuclear speckles and the ability of RS-containing proteins to engage in multivalent interactions have led to the proposal that such interactions contribute to speckle formation and organization. Consistent with this idea, depletion of the large RS-rich proteins SON or SRRM2 disrupts nuclear speckle organization^19-21^. Importantly, nuclear speckles are not homogeneous compartments. Scaffold proteins such as SON and SRRM2 are enriched toward the speckle interior, whereas spliceosomal components, including U1 and U2 snRNPs, are more prominently distributed toward the periphery^20^. Thus, nuclear speckles appear to be dynamically organized condensates in which different splicing factors occupy distinct but interconnected molecular environments.

The molecular interactions that organize these environments are closely linked to the process of spliceosome assembly. SR proteins recognize exonic splicing enhancer sequences through their RRMs, and through their RS regions interact with other splicing factors to promote recruitment of the U1 and U2 complexes to the 5′ and 3′ splice sites, respectively^22-31^. Through an unknown mechanism, U1 and U2 complexes further assemble and bring the two splicing sites together, followed by recruitment of U4/U5/U6 triple complex, removal of introns and connection of exons^32-36^. Among these interactions, those involving U1-70K, and U2AF1 are particularly relevant because they connect the two early spliceosomal recognition complexes^32-36^. Our previous studies demonstrated that the phosphorylated RS region of SRSF1 directly interacts with the RS-containing BAD1 region of U1-70K and with the RS region of U2AF1^37,38^.

These interactions are regulated by phosphorylation: phosphorylation of the SRSF1 RS region promotes its interactions with U1-70K and U2AF1, whereas phosphorylation of U1-70K or U2AF1 reduces their interactions with phosphorylated SRSF1^37,38^. Such phosphorylation-dependent interactions are well suited to provide reversible and dynamic control of spliceosomal assembly.

Although these observations establish extensive and regulated interactions among RS-containing splicing factors, an important question remains unresolved: do the protein–protein interactions that assemble early spliceosomal complexes also contribute to the formation and organization of nuclear speckles? Previous studies have implicated LLPS in nuclear speckle formation and RNA splicing, but it remains unclear how specific interactions among individual splicing factors contribute to condensate formation. In particular it is unknown whether interactions between SR proteins and SR-like proteins simply occur within pre-existing speckles or whether these interactions can actively drive or remodel the condensed phase. This distinction is important because the same multivalent interactions that recruit splicing factors to nascent transcripts could potentially also organize those factors within nuclear speckles. Defining the molecular basis of such interactions is therefore essential for understanding how nuclear speckles concentrate and organize the components required for spliceosome assembly.

Here, we used SRSF1, U1-70K, and U2AF1 as a defined model system to directly examine how interactions among RS-containing splicing factors contribute to phase separation. We found that these three proteins undergo co-phase separation in vitro and that U1-70K plays a central role in promoting condensate formation by both SRSF1 and U2AF1. We further identified multiple regions of U2AF1 that contribute to co-phase separation, including its RS region and an extensive electronegative surface within its RRM. We demonstrated that the BAD1 domain of U1-70K directly interacts with the U2AF1 RRM and identified the acidic surface of the RRM as an important determinant of this interaction. This interaction may contribute to the assembly of U1 and U2 complex. Finally, coarse-grained molecular simulations revealed a network of multivalent interactions involving the phosphorylated SRSF1 RS region, U1-70K BAD1, and the RS and acidic regions of U2AF1. Together, our results demonstrate that interactions among individual spliceosomal factors can directly promote co-phase separation and reveal a molecular interaction network through which splicing factors may be organized within nuclear speckles.

These findings provide a mechanistic link between the protein–protein interactions that drive early spliceosome assembly and the condensate-based organization of splicing factors in the nucleus.

## MATERIALS AND METHODS

### Molecular cloning and Protein purification

The DNA sequence encoding human U2AF1 FL (residues 1-240), RS deletion construct (residues 1-180), RRM (residues 43-149), or RS (residues 181-240) was cloned into the pSMT3 vector downstream of an N-terminal His6-SUMO tag. Constructs were expressed in E. coli BL21-CodonPlus (DE3) cells cultured in LB medium supplemented with 50 μg/mL of kanamycin and 50 μg/mL of chloramphenicol. Protein expression was induced with 0.5 mM IPTG at an absorbance (A600) of 0.6, followed by overnight incubation at 22 °C. Cells were harvested by centrifugation (4000 RCF, 15 min, 4 °C) and stored in -80 °C until purification.

### Purification of U2AF1 FL and RS deletion construct

The cells were resuspended in lysis buffer containing 6 M guanidinium-HCl, 2 M NaCl, 20 mM Tris-HCl (pH 7.5), 25 mM imidazole, 0.2 mM TCEP, and 0.5 mg/mL lysozyme, then sonicated in an ice-water bath. The lysate was clarified by centrifugation at 23,710 RCF for 40 min at 4 °C. The supernatant was applied to a 5-mL Ni-NTA resin column. Refolding and contaminant removal were achieved through stepwise washes (50 mL each) using refolding buffer containing 4.8 M, 3.6 M, 2.4 M, 1.2 M, and 0 M guanidinium-HCl in 20 mM Tris-HCl pH 7.5, 2 M NaCl, 25 mM imidazole, 0.2 mM TCEP, and 1 μM ZnCl_2_. The His6-SUMO-U2AF1 fusion protein was eluted using 30 mL of 20 mM MES (pH 6.0), 0.5 M arginine/glutamate, 0.5 M imidazole, and 0.2 mM TCEP. Eluted protein was concentrated and further purified using a Superdex 75 pg 16/600 column (Cytiva) equilibrated in 400 mM Arg/Glu (pH 6.0) with 0.2 mM TCEP. Purity was confirmed by SDS-PAGE.

### Purification of U2AF1 RRM and RS domain

The cells were resuspended in lysis buffer (20 mM Tris HCl, pH 7.5, 2 M NaCl, 25 mM imidazole, 0.2 mM TCEP, 0.5 mg/mL lysozyme, 1 tablet of protease inhibitor cocktail), then sonicated in an ice-water bath. The lysate was clarified by centrifugation at 23,710 RCF for 40 min at 4 °C. The supernatant was applied to a 5-mL Ni-NTA resin column and then washed with washing buffer (20 mM Tris HCl, pH 7.5, 2 M NaCl, 25 mM imidazole, 0.2 mM TCEP) followed by low-salt wash buffer (20 mM Tris HCl, pH 7.5, 0.1 M NaCl, 0.2 mM TCEP). Proteins were eluted using 20 mM Tris-HCl, pH 7.5, 250 mM NaCl, 0.5 M imidazole, 0.2 mM TCEP. Eluted protein was diluted with buffer A (20mM MES, pH 6.5, 0.2 mM TCEP) and loaded to a 5-mL Heparin column for U2AF1 RS or a Q column for U2AF1 RRM. Protein was eluted from ion-exchange columns using gradient elution with buffer B (20 mM MES, pH 6.5, 2 M NaCl, 0.2 mM TCEP). Peak fractions were confirmed by SDS-PAGE gel and concentrated for further use.

### U1-70K purification

The DNA encoding human U1-70K was subcloned into pSMT3. To improve yield, U1-70K was co-expressed with the chaperones DnaK and DnaJ (subcloned into pBB535; Addgene #27392) and with pRARE2 (Addgene #26242). Transformed BL21star cells were grown in TB medium at 37 °C to an OD600 of 1.0, at which point expression was induced with 0.5 mM IPTG, and the culture was continued for 16 hours at 25 °C. Cells were harvested by centrifugation (4,000 RCF, 15 min, 4 °C), and the pellet was resuspended in 20 mM Tris-HCl (pH 7.5), 25 mM imidazole, 0.1 mM TCEP, and 6 M guanidinium-HCl. The suspension was sonicated and clarified by centrifugation (23,710 RCF, 40 min; Beckman Coulter Avanti JXN-26, JA-20 rotor). The supernatant was loaded onto a 5 mL of HisPur Ni-NTA resin, washed, and eluted in 200 mM Arg/Glu, 20 mM MES (pH 6.5), 500 mM imidazole, 0.2 mM TCEP, and 8 M urea. The protein was further purified on a 5-mL HP SP column and buffer-exchanged into 800 mM Arg/Glu, 20 mM Tris-HCl (pH 8.5), 0.1 mM TCEP, and 0.02% NaN_3_ by centrifugal filtration.

### U1-70K BAD1 (residues 230-305)

The BAD1 construct was cloned into pSMT3 by mutagenesis PCR and expressed in BL21-CodonPlus (DE3) cells in LB medium. Cultures were grown at 37 °C to an OD600 of 0.6, induced with 0.5 mM IPTG, and continued for 16 hours at 22 °C. Cells were harvested by centrifugation (4,000 RCF, 15 min, 4 °C) and resuspended in 20 mM Tris-HCl (pH 7.5), 25 mM imidazole, 0.1 mM TCEP, and 6 M guanidinium-HCl. The cells were sonicated and clarified by centrifugation (23,710 RCF, 40 min; Beckman Coulter Avanti JXN-26, JA-20 rotor). The supernatant was loaded onto 5 mL of HisPur Ni-NTA resin, washed, and eluted in 500 mM imidazole, pH 5, 0.2 mM TCEP. The eluate was diluted 1:1 with SP buffer A (pH 5, 20 mM sodium acetate, 0.2 mM TCEP) and loaded onto a 5-mL SP column. Protein was eluted from SP column using gradient elution with buffer B (pH 5, 20 mM sodium acetate, 0.2 mM TCEP, 2 M NaCl). Peak fractions were confirmed by SDS-PAGE gel and concentrated.

### LLPS droplet assays

Before the assay, a glass bottom 96-well plate was treated with 200 µL of 1% Pluronic F-127 for 2 hours at room temperature and then washed with assay buffer 5 times. The proteins were mixed or added alone at a concentration of 1 µM in 100 µL assay buffer. The assay buffer is PBS, 0.2mM TCEP, and 0.02% Tween-20. The plate was incubated at room temperature for 24 hours and then observed under Cytation 5 microplate reader.

### Circular dichroism

CD data was collected on a JASCO J-815 CD machine. The U2AF1 RRM and mutant RRM were exchanged into buffer: 100 mM NaF, 20 mM K phosphate, pH 7.5, 0.1 mM TCEP. CD spectra were collected using 25 μM proteins in a 1-mm cuvette at room temperature.

### Molecular dynamics

Residue-level coarse-grained simulations involving phosphorylated proteins were conducted using CALVODOS force field in which each amino acid is represented by a single bead and nonbonded residue–residue interactions are described by a combination of stickiness (λ) parameters and salt-screened electrostatics treated via a Debye–Hückel term. Simulations were run in OpenMM [8.2.0] in the NVT ensemble using a Langevin integrator with a 10 fs timestep and a friction coefficient of 0.01 ps^−1^, at 300 K and an ionic strength of 150 mM. Phosphorylated residues were modeled using the pCALVADOS parameters, in which pSer and pThr beads carry increased size and molecular weight, reduced stickiness (λ_pSer ≈ 0.09, λ_pThr ≈ 0.007), and partial charges assigned from experimental pKa values at pH 7.5. Phosphorylation was modeled at all Ser residues within the RS domain of SRSF1 (residues 199, 201, 205, 207, 209, 211, 213, 215, 217, 223, 225, 227, 231, 234, 238, 242, 244, 246). The SRSF1 RRM domains (residues 16-91 and residues 121-196), U2AF1 Zinc and RRM (residues 11-180), and U1-70K RRM (residues 60-215) were kept as rigid bodies and the rest regions were treated as flexible regions.

For full-length SRSF1, U2AF1, and BAD1 simulations, AlphaFold structures were used as starting structures. In each system, 100 copies of each protein were inserted randomly into a cubic box where the concentration was kept at 5 mM. Each system was simulated for 1 µs with 3 independent replicas. Structured domains were restrained as rigid bodies, SRSF1 (residues 16-91, residues 121-196), U2AF1 (residues 11-180), and U1-70K (residues 60-215).

### ITC experiments

ITC experiments were conducted in PBS buffer, pH 7.4, and 0.1 mM TCEP. U2AF1 RRM prepared at 100 μM was titrated into 10 μM U1-70K BAD1. Heat of reaction was measured at 25 °C for 19 injections. Data analysis was performed using PEAQ analysis software.

Thermodynamic parameters were determined by fitting baseline-corrected data with a single-site binding model. ITC experiments were collected in a set of three to ensure data reproducibility.

## RESULTS

### Co-phase separation of U2AF1, SRSF1, and U1-70K

U2AF1, SRSF1, and U1-70K are predominantly localized to nuclear speckles, whose formation and maintenance are closely associated with liquid–liquid phase separation (LLPS). We therefore investigated the phase-separation behaviors of these proteins to gain insight into their potential contributions to nuclear speckle organization. To this end, we performed LLPS assays using fluorophore-labeled U2AF1 (red), SRSF1 (green), and U1-70K (blue). When examined individually, U2AF1 predominantly formed amorphous aggregates (Fig. 1A), whereas phosphorylated SRSF1 remained soluble under the same conditions. In contrast, U1-70K readily formed LLPS droplets.

**Figure 1.**
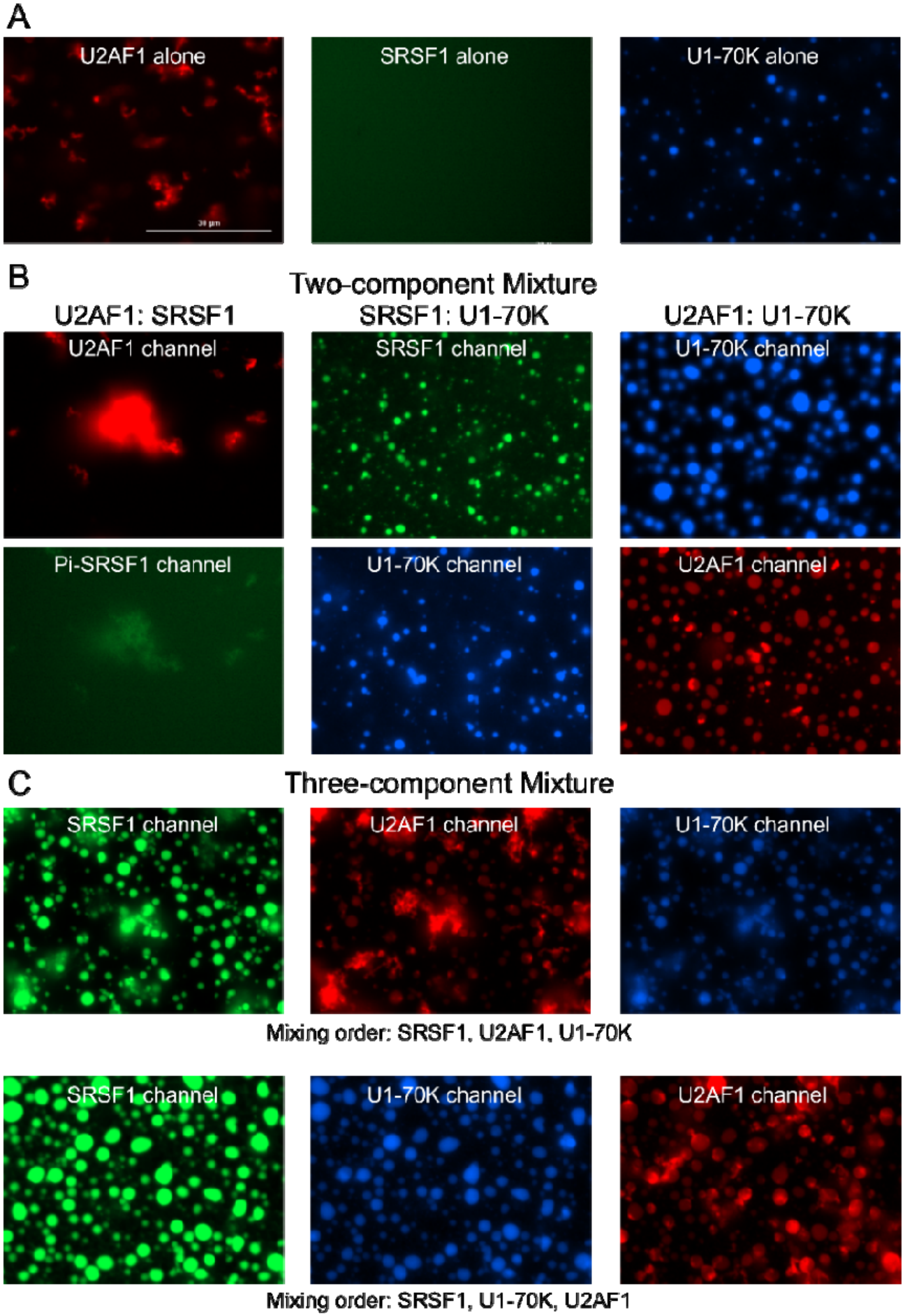
U2AF1, SRSF1, and U1-70K undergo co-phase separation in vitro. (A) Phase-separation behavior of individual proteins. U2AF1 forms amorphous aggregates, phosphorylated SRSF1 remains soluble at the tested concentration (1,000 nM), and U1-70K forms LLPS droplets. (B) Phase-separation behavior of binary protein mixtures: U2AF1:SRSF1 (left), SRSF1:U1-70K (middle), and U2AF1:U1-70K (right). The top and bottom rows show the same fields of view imaged through different fluorescence channels. (C) Co-phase separation of U2AF1, SRSF1, and U1-70K following sequential addition in different orders. In the top row, the proteins were mixed in the order SRSF1, U2AF1, and U1-70K; in the bottom row, the order was SRSF1, U1-70K, and U2AF1. U2AF1, phosphorylated SRSF1, and U1-70K were labeled with Alexa Fluor 594, Alexa Fluor 488, and Alexa Fluor 350, respectively. All droplet assays were performed in PBS supplemented with 0.1 mM TCEP and 0.02% Tween 20, with each protein at a final concentration of 1,000 nM. Samples were incubated at room temperature for 24 h before imaging.

We next examined the effects of pairwise protein interactions on phase separation. The U2AF1–SRSF1 mixture continued to form aggregates, similar to U2AF1 alone. In contrast, the SRSF1–U1-70K mixture formed droplets, suggesting that their interaction promotes LLPS. Interestingly, U2AF1 and U1-70K also formed LLPS droplets rather than the amorphous aggregates observed with U2AF1 alone or in the presence of SRSF1. This observation suggests that U1-70K can alter the phase-separation behavior of U2AF1, potentially through direct protein–protein interactions.

Finally, we examined the phase-separation behavior of all three proteins by sequentially mixing them in two different orders. When U1-70K was added last to the U2AF1–SRSF1 mixture, substantial U2AF1 aggregation persisted, although droplets containing all three proteins were also observed. In contrast, when U2AF1 was added last, only a small fraction of the protein formed aggregates, while the majority of all three proteins partitioned into co-LLPS droplets.

Together, these results demonstrate that U2AF1, SRSF1, and U1-70K can undergo co-phase separation and that the order of protein addition influences the resulting phase behavior. Notably, U1-70K plays an important role in promoting droplet formation by both SRSF1 and U2AF1, suggesting that it may contribute to the assembly and organization of nuclear speckles through its interactions with these two proteins.

### Identify essential U2AF1 domains for co-LLPS

Our previous studies identified key interaction hotspots mediating the interactions of SRSF1 with U1-70K and U2AF1^37,38^. Specifically, the phosphorylated RS region of SRSF1 directly interacts with BAD1 of U1-70K, which contains a central Arg-Ser-rich segment^37^. The phosphorylated SRSF1 RS region also interacts with the RS region of U2AF1^38^. Building on these findings, we sought to determine which structural domains of U2AF1 contribute to its co-LLPS with SRSF1 and U1-70K.

U2AF1 contains an atypical RNA recognition motif (RRM) that is structurally integrated with two flanking zinc fingers and an intrinsically disordered RS region^39,40^. Unlike many conventional RNA-binding protein RRMs, the U2AF1 RRM features an extensive electronegative surface (spheres in Fig. 2A). To dissect the contributions of these structural elements to co-LLPS, we generated four U2AF1 constructs: an RS-deletion construct encompassing the RRM and both flanking zinc fingers (ΔRS), the isolated RRM domain, the isolated RS region, and an RRM mutant (RRM Mut) in which acidic residues contributing to the electronegative surface were substituted with asparagine or glutamine. The proper folding of the ΔRS construct was validated by its specific binding to the N-terminal peptide of U2AF2, while the structural integrity of RRM Mut was confirmed by circular dichroism spectroscopy (Fig. 2B).

**Figure 2.**
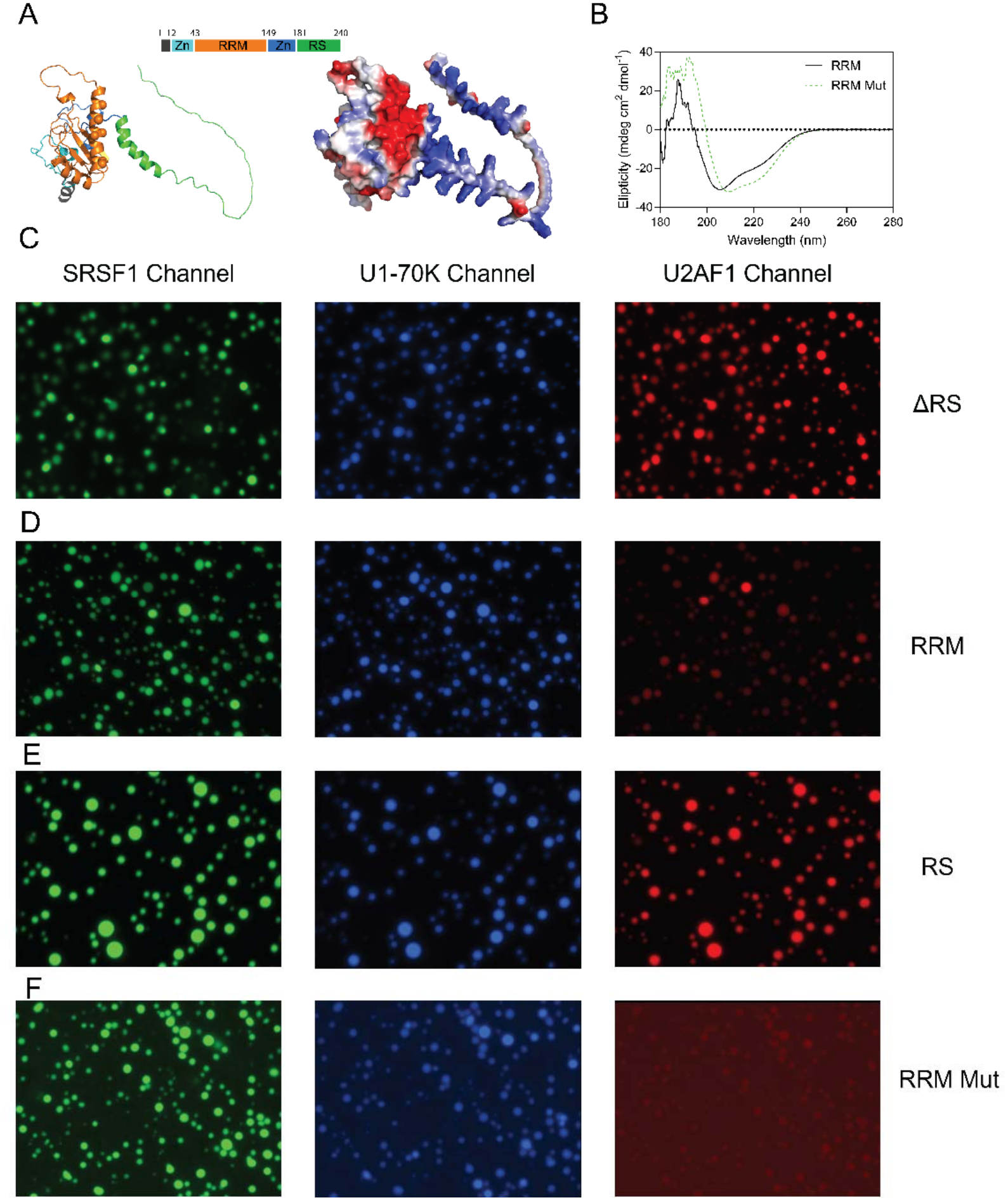
Identification of U2AF1 domains and structural features responsible for co-LLPS with SRSF1 and U1-70K. (A) Domain architecture of U2AF1 (top) and its structural representation in cartoon (left) and electrostatic surface potential (right). Acidic residues within the major electronegative surface patch are shown as spheres. These residues were substituted with asparagine or glutamine to generate the RRM mutant (RRM Mut). (B) Circular dichroism spectra of the wild-type U2AF1 RRM and RRM Mut. Co-LLPS of SRSF1, U1-70K, and U2AF1 containing (C) the RS-deletion construct (ΔRS), (D) the isolated RRM domain, (E) the isolated RS region, and (F) the RRM Mut, in which the indicated acidic residues (E76, E80, E83, E84, E90, E91, and D79) were substituted with glutamine or asparagine. U2AF1 constructs, phosphorylated SRSF1, and U1-70K were labeled with Alexa Fluor 594, Alexa Fluor 488, and Alexa Fluor 350, respectively. All droplet assays were performed in PBS supplemented with 0.1 mM TCEP and 0.02% Tween 20, with each protein at a final concentration of 1,000 nM. Samples were incubated at room temperature for 24 h before imaging.

We found that the ΔRS construct, which retains the RRM and its flanking zinc fingers, readily partitioned into droplets formed with SRSF1 and U1-70K (Fig. 2C). Compared with ΔRS, the isolated RRM exhibited a modestly reduced propensity for co-LLPS, as indicated by weaker droplet-associated fluorescence and increased background signal (Fig. 2D, right panel). This observation suggests that the flanking zinc fingers contribute to the co-LLPS behavior of U2AF1. The isolated RS region also participated in droplet formation with SRSF1 and U1-70K (Fig. 2E), indicating that both the structured RRM-containing region and the intrinsically disordered RS region harbor determinants that support co-LLPS. Notably, neutralization of the extensive electronegative surface of the RRM through acidic residue substitutions substantially reduced droplet formation (Fig. 2F).

Together, these results identify multiple structural determinants within U2AF1 that contribute to its co-LLPS with SRSF1 and U1-70K, including the RS region, the flanking zinc fingers, and the extensive electronegative surface of the RRM. These findings suggest that U2AF1 engages in multivalent interactions with SRSF1 and U1-70K through both its intrinsically disordered and structured regions.

### Interaction of U2AF1 and U1-70K

Our observation that U1-70K can convert U2AF1 from amorphous aggregates into LLPS droplets suggests a potential interaction between these two proteins (Fig. 1). Furthermore, mutation of the major electronegative patch on the U2AF1 RRM significantly reduces its co-LLPS with U1-70K (Fig. 2F), suggesting that this surface may mediate their interaction through electrostatic interactions. Notably, BAD1 is the most electropositive domain of U1-70K. We therefore hypothesized that the negatively charged surface of U2AF1 RRM interacts electrostatically with U1-70K BAD1. To test this hypothesis, we used isothermal titration calorimetry (ITC) to measure the binding affinity between the two domains. ITC measurements confirmed their direct interaction, with a dissociation constant (Kd) of 330 ± 40 nM (Fig. 3).

**Figure 3.**
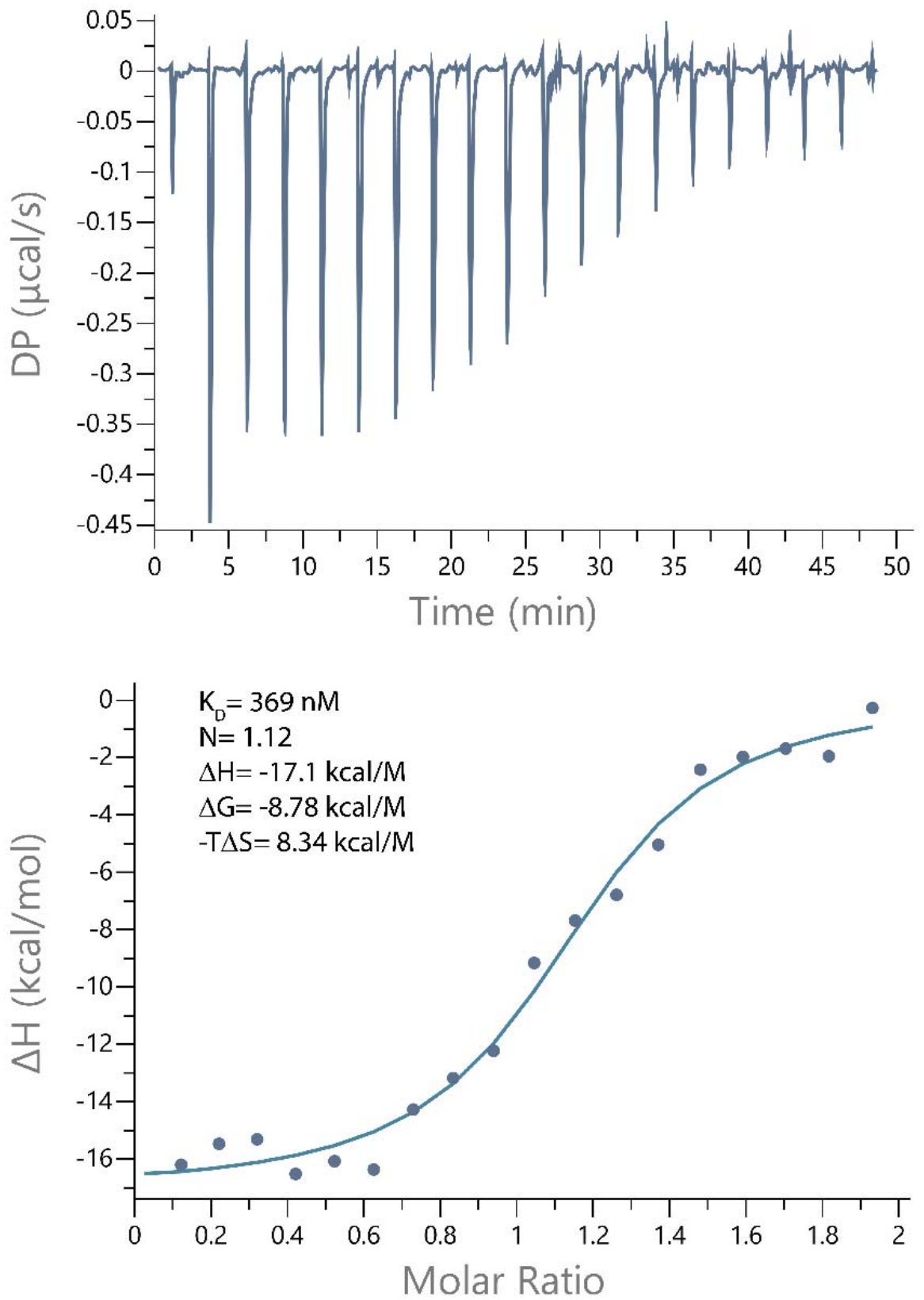
Representative ITC titration profile of U1-70K BAD1 and U2AF1 RRM. U1-70K BAD1 (100 μM in syringe) was stepwise titrated into U2AF1 RRM (10 μM). ITC experiments were repeated three times.

### Identification of the key domains responsible for SRSF1, U2AF1, and U1-70K co-LLPS using MD simulation

To gain molecular-level insight into the interactions driving LLPS among SRSF1, U1-70K, and U2AF1, we performed coarse-grained molecular dynamics simulations using CALVADOS^41^.

After the systems reached equilibrium, we analyzed intermolecular contact frequencies across the simulation ensembles (Fig. 4, supplemental movie). Consistent with our previous experimental findings, the phosphorylated RS region of SRSF1 emerged as a major interaction hotspot, engaging both U1-70K BAD1 and the RS region of U2AF1. In addition, the simulations revealed interactions between the acidic patch of U2AF1 and U1-70K BAD1, consistent with our droplet assays and ITC measurements.

**Figure 4.**
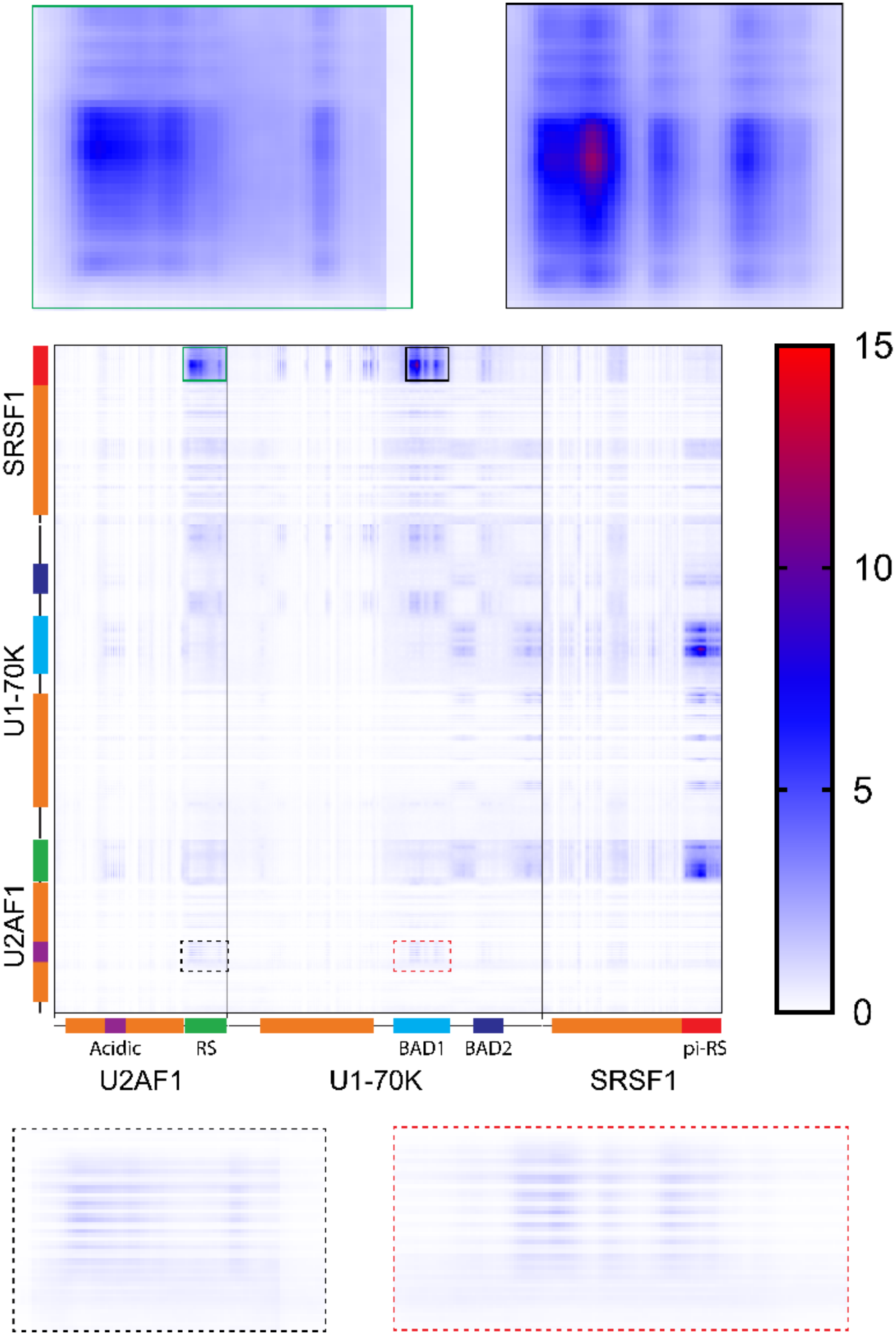
co-LLPS of U2AF1, SRSF1, and U1-70K simulated by CALVODOS. The color gradient scale indicates the number of intermolecular contacts per frame. Orange bars indicate RRM domains. Boxed regions indicate the interactions of interest and are zoomed in.

Notably, the acidic residues comprising the electronegative patch of U2AF1 are located on the solvent-exposed surface of an α-helix. Consequently, when the intermolecular contact frequencies are mapped onto the primary sequence, these interactions appear as a series of regularly spaced bands. In comparison with heterotypic interactions (off-diagonal blocks), homotypic interactions (diagonal blocks) were generally weaker, particularly for SRSF1 and U2AF1. This observation is consistent with the limited propensity of these two proteins to undergo LLPS individually. In contrast, U1-70K exhibited prominent homotypic interactions mediated by BAD1, which may contribute to its intrinsic propensity to undergo LLPS (Fig. 1A).

## DISCUSSION

### The unique role of RS regions in mediating co-LLPS of nuclear speckle proteins

Nuclear speckles are dynamic nuclear compartments enriched in pre-mRNA transcripts and numerous RNA-processing factors, particularly proteins involved in pre-mRNA splicing. A notable feature of many nuclear speckle-associated splicing factors is the presence of arginine-serine (RS)-rich regions. These include canonical SR proteins, SR-related proteins, and other splicing regulators such as SON, SRRM1, SRRM2, RBM25, U1-70K, U2AF1, and U2AF2. Among these RS-containing proteins, SON and SRRM2 are proven scaffolding molecules of nuclear speckles^19-21^. SON contains two segments of RS-rich regions (around 160 and 230 residues). SRRM2 also possesses around 180 RS repeats throughout the protein. The widespread occurrence of RS-rich regions and dense RS repeats in nuclear speckle scaffolding raise the possibility that RS regions play a unique role in the assembly and maintenance of nuclear speckles through multivalent interactions. Our findings provide experimental support for this concept by demonstrating that RS-mediated interactions drive co-LLPS among SRSF1, U1-70K, and U2AF1.

RS regions possess several physicochemical properties that make them particularly suitable for mediating multivalent interactions. Their high arginine content confers strong positive electrostatic potential, allowing them to interact with negatively charged molecules, including pre-mRNA and acidic protein surfaces. Such charge-mediated interactions may contribute to the association of SR proteins with pre-mRNA. Arg residues also have the capacity to form cation-π interactions with sidechains of aromatic residues and even arginine. Our previous study on SRSF1 found that its RS interacts with the RRM domains via simultaneous salt-bridges and cation-π interactions. This type of inter-domain interactions is responsible for the LLPS tendency of SRSF1 and is conserved throughout the SR protein family^42^. In addition, RS regions undergo extensive phosphorylation, primarily mediated by SRPK and CLK family kinases, introducing negative charges that substantially alter their interaction properties by at least three ways^43-47^. Firstly, phosphorylated serine residues interact with adjacent arginine and therefore the inter-domain RS/RRM interactions are switched to intra-domain interactions within RS^47^. This interacting mode switch explains the reduce LLPS tendency of SRSF1 upon phosphorylation^47^. Secondly, our previous studies demonstrated that phosphorylation of the SRSF1 RS region promotes its interactions with U1-70K BAD1 and the RS region of U2AF1^37,38^. Thirdly, phosphorylation of RS abolishes its ability to bind with RNA^48^. In summary, phosphorylation of RS reduces the LLPS tendency of SR proteins and interactions with RNA but promotes co-LLPS with U1-70K and U2AF1.

RS-mediated interactions may represent a general mechanism underlying the assembly of nuclear speckles. In particular, phosphorylation may not function as a simple on/off switch for phase separation. Rather, both phosphorylated and unphosphorylated RS regions can participate in multivalent interactions, although their interacting partners and affinities may differ. This distinction may help explain how SR proteins remain associated with nuclear speckles despite undergoing dynamic changes in phosphorylation during the splicing cycle. Importantly, phosphorylation can rewire the interaction network rather than simply promote or inhibit LLPS. Phosphorylation of SRSF1 enhances its interactions with U1-70K and U2AF1, whereas phosphorylation of U1-70K or U2AF1 weakens their interactions with SRSF1. Such differential effects of phosphorylation may provide a mechanism for fine-tuning the interactions and subnuclear distribution of individual splicing factors within nuclear speckles. More broadly, phosphorylation-dependent changes in interaction specificity could facilitate the dynamic exchange of splicing factors during different stages of pre-mRNA processing.

### U2AF1 employs multiple interaction interfaces to participate in nuclear speckle assembly

An additional important finding of this study is that U2AF1 interacts directly with U1-70K through distinct protein domains. Our ITC measurements demonstrated a relatively strong interaction between U2AF1 RRM and U1-70K BAD1, with a dissociation constant of approximately hundreds nM. The interaction is further supported by our co-LLPS assays, in which U1-70K converts U2AF1 from amorphous aggregates into LLPS droplets. Our mutational analysis identified the extensive electronegative surface of U2AF1 RRM as an important determinant of this process. This surface is complementary to the highly electropositive BAD1 domain of U1-70K, suggesting that electrostatic interactions contribute to their association. In addition, the zinc fingers flanking the U2AF1 RRM enhance its co-LLPS behavior, while the RS region provides another interaction interface. Together, these findings suggest that U2AF1 engages in multivalent interactions through both structured and intrinsically disordered regions. Such a combination of interaction interfaces may allow U2AF1 to participate in complex protein interaction networks within nuclear speckles.

The interaction between U2AF1 and U1-70K may also have functional implications beyond nuclear speckle organization. U1-70K is a component of the U1 snRNP, which recognizes the 5′ splice site, whereas U2AF1, as part of the U2AF heterodimer, contributes to recognition of the 3′ splice site. During early spliceosome assembly, these factors participate in the recognition of the two splice-site regions, followed by recruitment and rearrangement of additional spliceosomal components. The direct interaction between U1-70K and U2AF1 identified in this study raises the possibility that their association helps coordinate communication between the 5′ and 3′ splice-site recognition complexes and efficient spliceosome assembly. Although further experiments are needed to establish its functional contribution to splice-site bridging, our findings provide a potential molecular basis for such coordination.

Interestingly, the order of protein addition also influences the resulting phase behavior of U2AF1, SRSF1, and U1-70K. The distinct outcomes observed when U1-70K or U2AF1 was added last suggest that the assembly pathway can influence the formation of aggregates versus co-LLPS droplets. This observation raises the possibility that the initial interactions among splicing factors influence subsequent recruitment and organization of additional components. In the cellular environment, where proteins undergo continuous exchange and are subject to dynamic post-translational modifications and RNA interactions, such pathway-dependent assembly could contribute to the dynamic organization of nuclear speckles.

Collectively, our findings support a model in which nuclear speckle assembly is governed by multivalent interactions involving both RS-rich intrinsically disordered regions and complementary structured protein surfaces. RS-mediated interactions provide a common molecular framework for interactions among splicing factors, while phosphorylation and additional electrostatic interfaces regulate interaction specificity and strength. The ability of proteins such as U1-70K to promote the condensation of otherwise soluble or aggregation-prone components further suggests that individual splicing factors can act as interaction hubs within this network. These principles may extend beyond SRSF1, U1-70K, and U2AF1 to other RS-containing proteins enriched in nuclear speckles, providing a broader framework for understanding the molecular organization and dynamic regulation of these nuclear compartments.

## Author contributions

ZZ, JSS, and JZ designed the research, analyzed the data, and wrote the manuscript. ZZ and JSS performed research.

## Acknowledgements

This work was supported by the United States National Institutes of Health (R35GM147091 to Jun Zhang).

